# A hybrid nano-composite PVA-AuNPs stabilized platform for enhanced and durable Raman signal

**DOI:** 10.64898/2026.12.14.773843

**Authors:** P E Nafrin, Hari M Varma, Kavita Sharma

**Author notes:** Corresponding author’s mail Id –.

## Abstract

Surface-Enhanced Raman Spectroscopy (SERS) enables highly sensitive, label-free molecular detection but is often limited by poor substrate stability and signal reproducibility. In this work, a polyvinyl alcohol (PVA)-stabilized gold nanoparticle (AuNP) SERS substrate, is developed to overcome these challenges. AuNPs synthesized via the inverse Turkevich method were characterized using UV–Visible spectroscopy and transmission electron microscopy (TEM). An optimized 4% PVA matrix effectively suppresses nanoparticle aggregation while preserving plasmonic hotspot formation, achieving Raman signal enhancement of ∼10^3^ and a limit of detection of 10^−10^ M. A key novelty of this study is the long-term substrate stability of 30 days along with information of effective stability zone and instability zone, which remains largely unreported for SERS platforms. Creatinine, a clinically relevant biomarker for kidney function, was used as the model analyte. The substrate exhibits high repeatability (2.4% error over five measurements), rapid response time (5–8 s) and high sensitivity, offering a reliable platform for practical applications such as biomedical diagnostics, chemical sensing, environmental monitoring, and food safety analysis.

## 1. Introduction

Raman spectroscopy is a vibrational spectroscopic method that probes molecular vibrations by measuring the inelastic scattering of monochromatic light, providing a unique “fingerprint” spectrum for chemical identification [1]. Its advantages include label-free, non-destructive, and highly specific molecular identification, which has made it widely applied across chemistry, material science, and biomedical research [2]. Despite these strengths, spontaneous Raman scattering signals are inherently weak, typically yielding only about one in 10^7^ photons contributing to the inelastic (Raman) scattering process, which limits its sensitivity for low-concentration analyte detection [3].

To address this limitation, Surface-Enhanced Raman Spectroscopy (SERS) was developed, wherein plasmonic nanostructures (commonly noble metal nanoparticles) amplify local electromagnetic fields at their surfaces (called “hotspots”), increasing Raman signal intensities [4]. The intense localized surface plasmon resonance near the metal nanoparticle surfaces can increase Raman cross-sections by many orders of magnitude, enabling the detection of trace analyte concentrations even down to single molecules in ideal conditions [3], [4]. The main enhancement mechanisms in SERS include electromagnetic amplification due to plasmonic fields and chemical enhancement from charge transfer effects between the surface and adsorbed molecules [5]. Due to its combined molecular specificity and ultrahigh sensitivity, SERS has seen extensive application in chemical sensing and bioanalysis [1]. Surface-enhanced Raman spectroscopy (SERS) has emerged as a powerful tool for biomedical detection of nucleic acids, proteins, metabolites, and pathogens, driven by advances in substrate design, nanotags, and signal processing, though challenges in reproducibility and clinical translation persist [3] – [7]. Progress from early silver colloids to advanced nanostructures—including porous silicon-supported AgNPs, plasmonic paper, CNT composites, Au paraparticles, and hybrid Ag/graphene or Ag/ZnO systems—has enabled ultralow detection limits (up to 10^−14^ M) and sensitive detection of clinical and food analytes such as procalcitonin and melamine [8] – [14].

With respect to creatinine detection, a biomarker for renal function, several SERS approaches have been explored. In 2021, Jiang et al. fabricated Au@MIL-101(Fe) metal-organic framework composites with in-situ grown AuNPs, enabling sensitive creatinine detection in urine with a detection limit around 0.1 μM [15]. Zhang and coworkers developed hexagonal boron nitride/gold nanocomposites (h-BN/Au NCs) for ultrasensitive creatinine detection via SERS, demonstrating well-defined linear detection ranges in the 10^−2^–10^−6^ M regime [16]. Most recently, a 2024 solution-based SERS platform using mercaptopropionic acid-capped silver-coated gold nano stars achieved remarkably low limits of detection (<15 pM) for creatinine in human saliva and sweat, though such solution systems still face adsorption and stability challenges [17]. These studies collectively demonstrate the ability of tailored nanostructures to enhance Raman signals but also reveal common issues including substrate stability and reproducibility across measurements. David-Benjamin Grys, demonstrated a study to eliminate variance (RSD<1%) and enhance stability by controlling the interparticle spacing and aggregation time [18].

From last few decades, Polymeric binding agents have been extensively employed to improve the stability, mechanical integrity, and functional performance of nanomaterial-based platforms [19]. Among various synthetic polymers, polyvinyl alcohol (PVA) has gained significant attention due to its excellent water solubility, film-forming ability, chemical stability, and strong intermolecular interactions [20] – [25]. PVA is a synthetic, non-toxic, and biocompatible polymer composed of repeating vinyl alcohol units containing abundant hydroxyl (–OH) groups, which enable effective hydrogen bonding and surface interactions without altering the intrinsic properties of embedded nanomaterials [26].

In aqueous environments, PVA readily forms a physically crosslinked hydrogel network without the need for additional chemical crosslinkers. This property allows PVA to act as an effective binding and stabilizing matrix for dispersed nanostructures, preventing uncontrolled aggregation while maintaining uniform spatial distribution. Importantly, the hydroxyl groups of PVA can interact strongly with metal nanoparticle surfaces through hydrogen bonding and weak coordination interactions, thereby restricting nanoparticle mobility and preserving interparticle spacing [26], [28]. Because of its versatile properties, polyvinyl alcohol (PVA) has been widely adopted across biomedical, industrial, and pharmaceutical applications. Its flexibility, good tensile strength, ductility, biocompatibility, low toxicity, biodegradability, and excellent water retention capacity make it suitable for use in artificial organs, regenerative medicine, wound dressings, surgical sutures, and contact lenses. In the pharmaceutical field, it serves as a binding material in the preparation of drug-loaded tablets [29] – [30]. Beyond these applications, PVA plays an important role in nanomaterial synthesis, where it acts as a stabilizing and structure-directing agent [31]. It can influence the morphology, size, and dispersion of nanostructures, thereby unaffecting their overall material properties. Variations in PVA concentration may alter the physical and structural characteristics of the resulting nanomaterials, making concentration optimization an important factor in controlled synthesis [33].

In this study, PVA is employed not merely as a passive binder but as an active stabilizing agent to construct a reliable SERS sensing platform. The PVA gel network immobilizes AuNPs while preserving plasmonic coupling necessary for Raman signal enhancement. This strategy enables improved signal stability, enhanced repeatability, and reduced interference effects, making the platform suitable for sensitive molecular detection.

The stabilized SERS substrate is evaluated using creatinine as a model analyte, due to its clinical relevance as a biomarker for chronic kidney disease (CKD).

To achieve these objectives, we have synthesized gold nanoparticles using a simplest chemical method that is Inverse Turkevich citrate reduction method [34], and confirmed with the UV-Visible and TEM characterizations. Different samples of creatinine are prepared with a varying concentration within the concentration range of 10^-2^ to 10^-7^ M by taking into consideration the pathophysiological range of creatinine in human urine (mM), blood (µM) and saliva (µM). Raman spectra are observed using conventional Raman spectroscopy. Synthesized gold nanoparticles are used for Raman signal enhancement. To overcome the stabilizing challenge of SERS substrate, PVA concentration is optimized in AuNPs for creatinine least detectable concentration, and further used to make a highly stable and durable SERS substrate. Stability of the substrate is evidenced by keeping the substrate in vacuum encapsulated environment and used same substrate multiple times for 40 days. Accuracy and error analysis of observed data are investigated by taking Raman spectrum of each creatinine concentration five times. A systematic comparison of sensitivity and enhancement factor among conventional Raman, SERS, and PVA-stabilized SERS platforms was carried out to demonstrate the superiority of the PVA-stabilized configuration in achieving high sensitivity, improved stability, enhanced durability, and accurate signal performance.

To the best of our knowledge, this is the first report on stabilization of SERS signal. Authors believe that this stabilization strategy represents a meaningful step toward the development of practical and reliable SERS substrates suitable not only for biomedical diagnostics, but also for chemical sensing, environmental monitoring, food safety analysis, and on-site detection systems where reproducibility and long-term performance are essential.

## 2. Materials used and sample preparation

### 2.1 Materials used

In this study, hydrogen tetrachloroaurate trihydrate (HAuCl₄·3H₂O), trisodium citrate (Na₃C₆H₅O₇), polyvinyl alcohol (PVA), creatinine (C₄H₇N₃O), hydrochloric acid (HCl), nitric acid (HNO₃), acetone, Milli-Q water, and deionized (DI) water were used without any further purification. HAuCl₄·3H₂O and Na₃C₆H₅O₇ were used for the synthesis of gold nanoparticles. Polyvinyl alcohol was used as the hydrogel matrix, while creatinine served as the target analyte. These chemicals were purchased from Sigma-Aldrich. Hydrochloric acid and nitric acid, purchased from Alfa Aesar were used to prepare the aqua regia solution. A magnetic stirrer (Lab-Sol, India) equipped with a hot plate was used for continuous stirring at a constant temperature. Milli-Q water and acetone were used for cleaning purposes, while DI water was used to prepare creatinine solutions of varying concentrations.

### 2.2 Sample preparation

Considering the pathophysiological range of creatinine in human urine (mM), blood (µM) and saliva (µM), creatinine samples were prepared with varying concentrations ranging from 10^−2^ M to 10^−7^ M from already prepared 0.1 M stoke solution following serial dilution. 2 μL concentration of each sample was drop-casted onto cleaned silicon wafers and allowed to dry before Raman measurements. Reason of preferring silicon wafer as a substrate over glass and similar substrates is high fluorescence in glass that interfaces with Raman signal, but Silicon has only one but prominent peak at 520 cm^-1^. As peaks for creatinine ranges from 600 cm -1 to 1500 cm-1 (in solution form), Silicon peak does not interfere with creatinine peaks. A conventional reflection mode Raman Spectrometer (*Renishaw*) with laser wavelength of 532 nm is used to collect the Raman signal.

## 3. Methodology

In this study, the creatinine samples were prepared by taking into consideration the pathophysiological range of creatinine in human urine (mM), blood (µM) and saliva (µM) as discussed in **section 2.2**. As the concentration of creatinine decreases, intensity of Raman signal also reduces and becomes invisible. Gold nanoparticles were synthesized for Raman signal enhancement. These synthesized nanoparticles are drop-casted on silicon wafer and dried. Prepared creatinine concentrations also drop-casted over AuNPs and observed Raman spectra. This mechanism of enhancement originates from localized surface plasmon resonance (LSPR) in metallic nanostructures such as gold or silver nanoparticles. When incident laser light excites these nanostructures, it induces collective oscillations of conduction electrons, creating intense localized electromagnetic fields near the metal surface [3]. Since stability of the SERS platform has been a challenge, we have designed and developed a PVA-AuNPs substrate. As the concentration of PVA affects the properties of the material and nanostructure, an optimization study was performed. Then stabilization study has been performed by repeating the experiment multiple time for long time period with substrates from the same batch. Furthermore, the comparative study has also been done between all three substrate configurations: (a) Creatinine (b) AuNPs + creatinine (c) PVA +AuNPs +creatinine along with traditionally existing SERS substrates.

## 4. Synthesis and Characterization

### 4.1. Synthesis of gold nanoparticles

AuNPs were synthesized using the Inverse Turkevich citrate reduction method that is motivated from original Turkevich citrate reduction method [34]. The complete procedure AuNPs synthesis is explained in **Annexture A.1** in detail. To assess the stability of the synthesized AuNPs and maintain the pH level, under physiological conditions, 0.1 mM phosphate-buffered saline (PBS)/BSA was added to a portion of the nanoparticle solution, while another sample without buffer served as a control.

### 4.2 Characterization

The synthesized AuNPs were characterized using UV–Visible spectroscopy and transmission electron microscopy (TEM). These characterizations were done in central facility, IIT Bombay itself.

#### 4.2.1 UV Visible Spectroscopy

UV–Vis Spectroscopy was used to confirm the synthesis of gold nanoparticles by measuring the surface plasmon resonance (SPR) peak of the nanoparticles. UV–Vis Spectrum of gold salt was used as baseline for peak comparison. AuNPs immediately dispersed in PBS/BSA solution shows an absorbance peak at 528.5nm. This peak shifts towards red (increasing wavelength) for AuNPs without buffer solution because gold particles start aggregating. Absorbance spectra for gold salt, AuNPs with and without buffer solution can be depicted from **Fig. 1**. The absorption peaks of PBS buffer and bovine serum albumin (BSA) solution appear at 225 nm and 270 nm that does not interfere with the absorption peaks of AuNPs as reported in [35].

**Fig.1.**
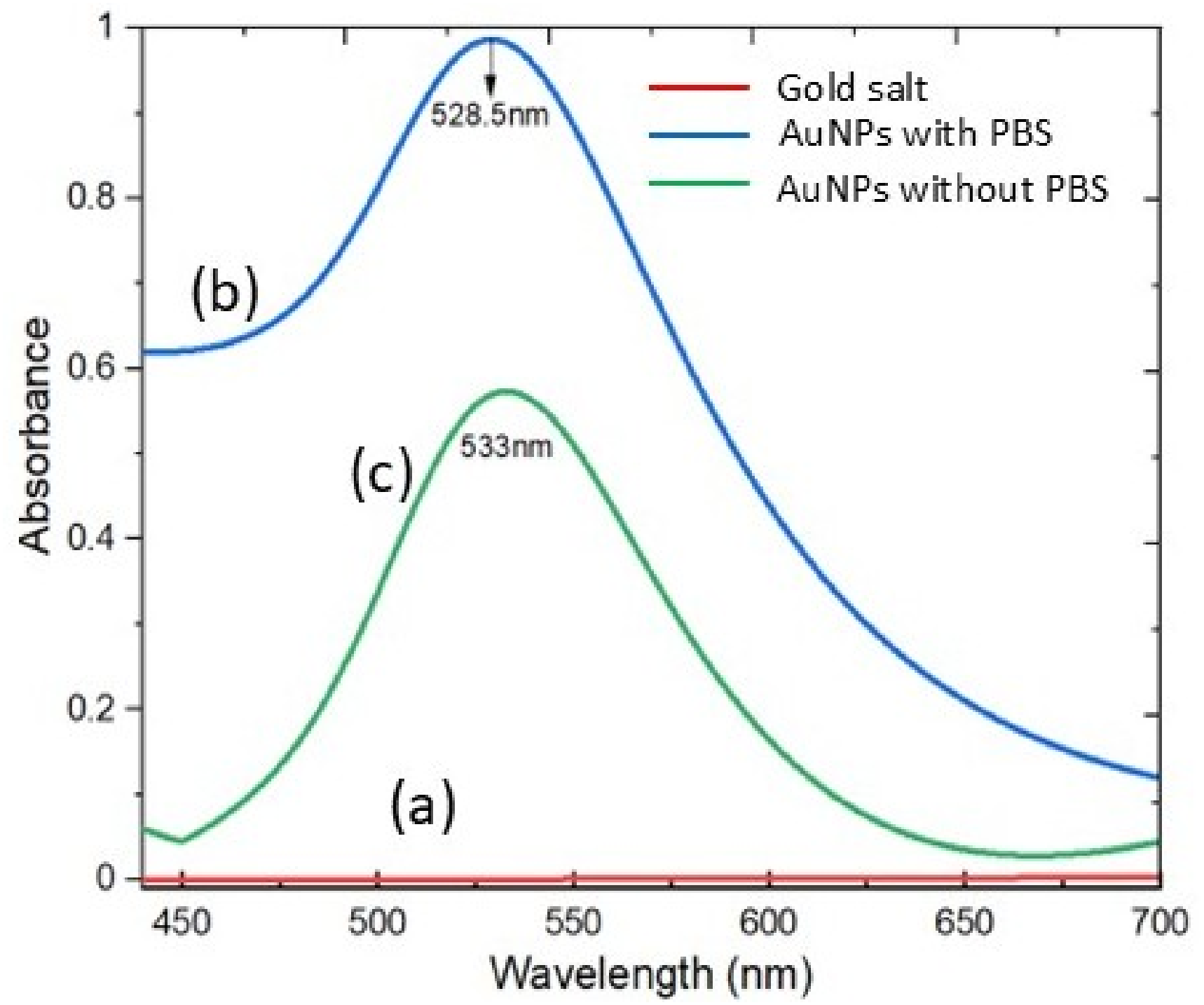
UV – Visible spectra for (a) gold salt (b) AuNPs without PBS buffer (c) AuNPs with PBS Buffer

#### 4.2.2 Transmission Electron microscopy

Transmission Electron microscopy (TEM) is used to investigate the size, shape and surface morphology of AuNPs. TEM analysis revealed the shape of AuNPs, such as spherical, oval, hexagonal and triangular as shown in **Fig. 2(a)** with 50 nm high resolution TEM image. Further analysis of TEM images using ImageJ software revealed an average particles size of 20 nm (ref. **Fig. 2(b)**). Due to coating of PVA on AuNPs, the sharpness in shape of the nanoparticles is decreased and overall shape is spherical and ovel as shown in **Fig. 2 (c)** and bonding of two nanoparticles with PVA gel (marked with red circle) can be clearly evidenced from **Fig. 2 (d)** that resembles with the hypothesis shown as schematic of AuNPs – PVA bonding.

**Fig.2.**
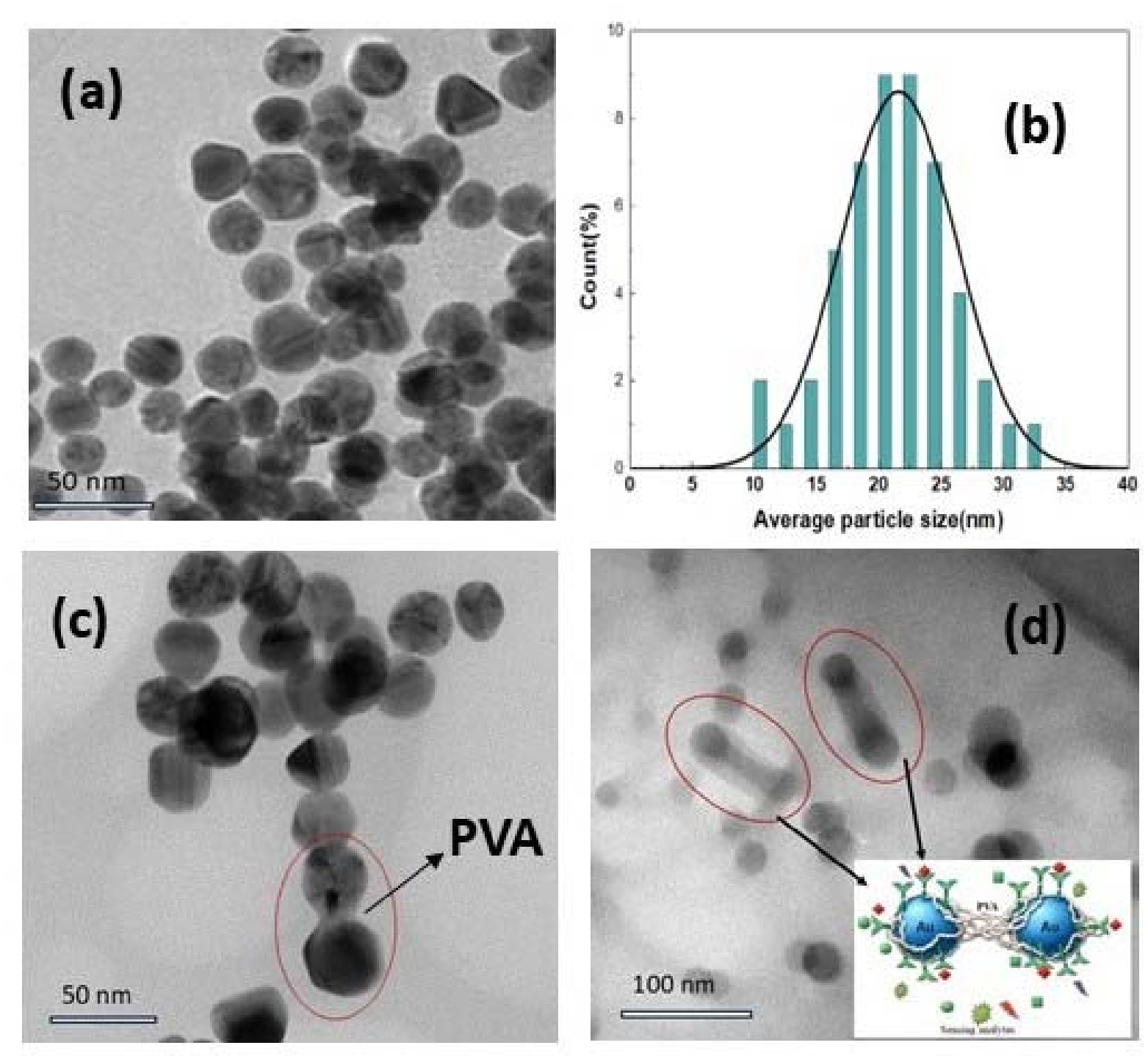
Represents HRTEM images (a) synthesized AuNPs for resolution (b) average particle size, (c) and (d) shows AuNPs linked with PVA gel (red circles) for 50 nm and 100 nm resolution respectivly, that resembles with the schematic of AuNPs – PVA bonding

Obtained TEM data is consistent along with the observed SPR band, confirming successful synthesis and stability. These results validated the successful synthesis of AuNPs with suitable size and morphology for the use in surface-enhanced Raman scattering (SERS) applications.

## 5. Result and discussion

### 5.1. Raman and SERS analysis for stability investigation

A set of samples with varying concentrations (10^−2^ M to 10^−7^ M) of creatinine was prepared as discussed in **section 2.1**. Then, a 2 μL concentration from each sample was drop-casted onto silicon wafers cleaned with ethanol. Drop-casted samples were allowed to dry at room temperature before Raman measurements. A prepared concentration series of creatinine solutions was analysed using sophisticated Raman spectroscope in central facility of IIT Bombay itself. Raman spectra of powdered and aqueous creatinine can be seen from **Annexture A.2** showing shift in dominant peak from 671 cm^−1^ to 678 cm^−1^. As expected, the Raman intensity at 678 cm^−1^ decreased with decreasing concentration as shown in **Fig. 3 (a)**. A linear relationship was observed while plotting the logarithm of concentration versus peak intensity at 678 cm^−1^, yielding a high correlation coefficient of R² ≈ 0.939, indicating good quantitative reliability within this range as shown in **Fig. 3 (b)**. Error bars in the plot indicates the error observed while repeating the experiment 5 times (immediately, fresh samples) and the numerical value of error is observed ∼ 10%. Average response time to obtain Raman spectra observed is 22-30 sec for each concentration. It is observed that, the peak intensity of 54.46 is distinctly detectable at 10^−6^ M and the peak disappeared at 10^−7^ M. The calculated limit of detection (LOD) for conventional Raman is 10^−6^ M, demonstrating a reasonably sensitive detection limit, near the clinical threshold for physiological creatinine (∼100 µM). This confirmed the limitation of Raman spectroscopy for creatinine detection below this pathophysiological range in biological environments such as blood/Sliva/sweat.

**Fig.3.**
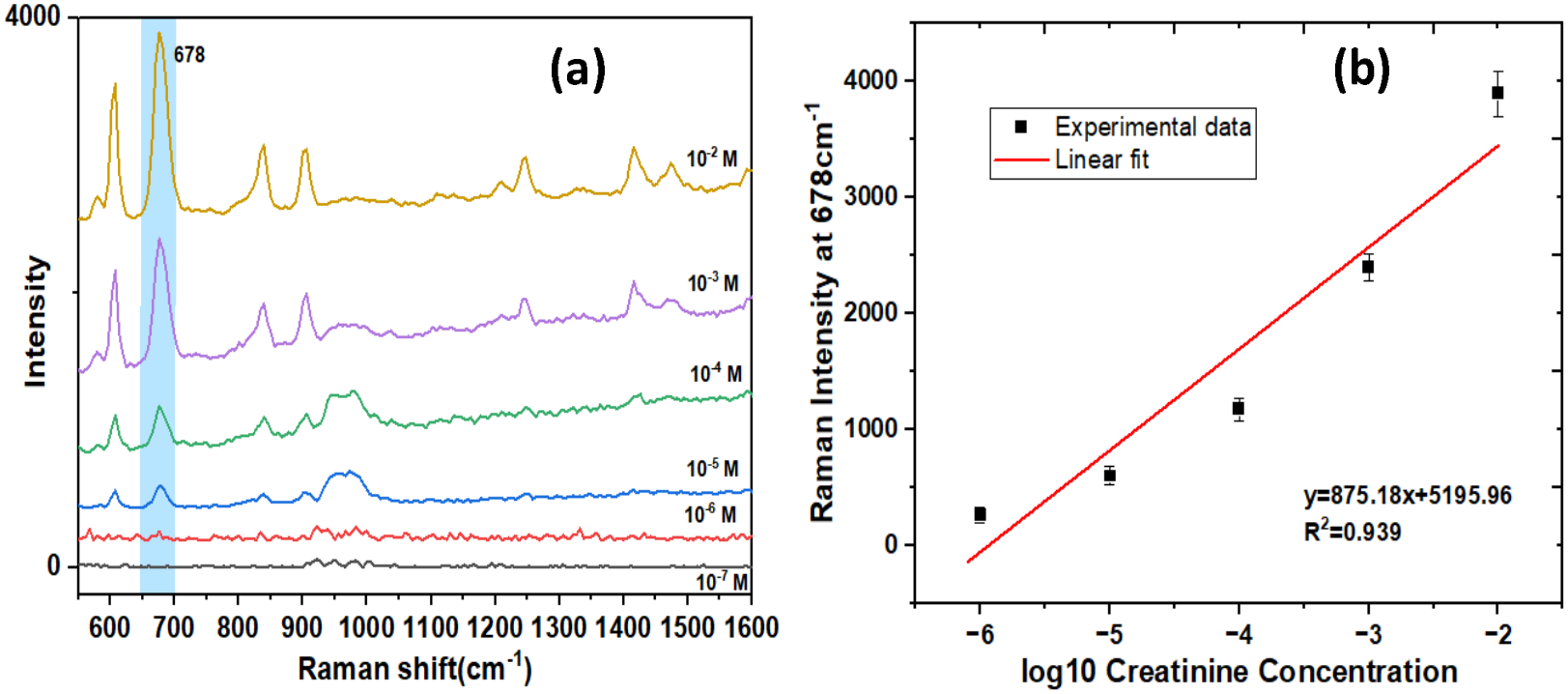
(a) Raman spectra for varying concentrations of creatinine (10^−2^ to 10^−7^ M) (b) logarithmic plot of Raman intensity at 678cm^−1^ versus creatinine concentrations

To enhance the Raman signal at lower concentrations, a thin layer of synthesized AuNPs drop-casted on a silicon substrate and allowed to dry at room temperature in a closed environment to avoid contamination. A 2 μL concentration of 10^−7^ M creatinine solution was then applied onto the semi-dried AuNPs surface using micropipette and again dried at room temperature. Raman spectra collected using the same parameters as for conventional Raman to assess enhancement due to the SERS effect. On drop-casting creatinine over the AuNPs layer, the peak at 678 cm^−1^ reappeared with an improved intensity from ∼6.5 (in conventional Raman) to 766 in SERS, confirming significant enhancement due to plasmonic effects of the gold nanostructures.

The enhancement factor (EF) is a quantitative measure that describes how much the Raman signal of a molecule is amplified when measured using Surface-Enhanced Raman Spectroscopy (SERS) compared to normal (non-enhanced) Raman spectroscopy [2]. In the present study, the exact number of creatinine molecules effectively participating in the SERS process on the drop-casted PVA-AuNP substrate could not be experimentally determined. Therefore, considering *N*_SERS_ = *N*_Raman_, a relative enhancement factor was estimated by taking the ratio of the measured SERS and Raman intensities. Based on this approach, a relative EF of approximately 10^2^ was obtained.

Since this study is more focussed about the stability and durability of the SERS signal and also as per the challenges mentioned in literature, a time study has been done with constant concentration (10^−7^ M) and same environmental conditions. SER spectra were observed for different times span, say, t_1,_ t_2_, t_3_, t_4,_ and t_5_ that are 0 hr (initial observation), after 1hr, 3 hr, 5 hr and 7 hr respectively. A gradual decrease in intensity with time can be clearly seen from **Fig. 4 (a)** that eventually indicated the limited durability and stability of the Raman signal. Error bars in the plot indicates the change in intensity observed while repeating the experiment 5 times (immediately, fresh samples) and the average numerical value of error is observed 6 % as shown in **Fig. 4 (b)**.

**Fig.4.**
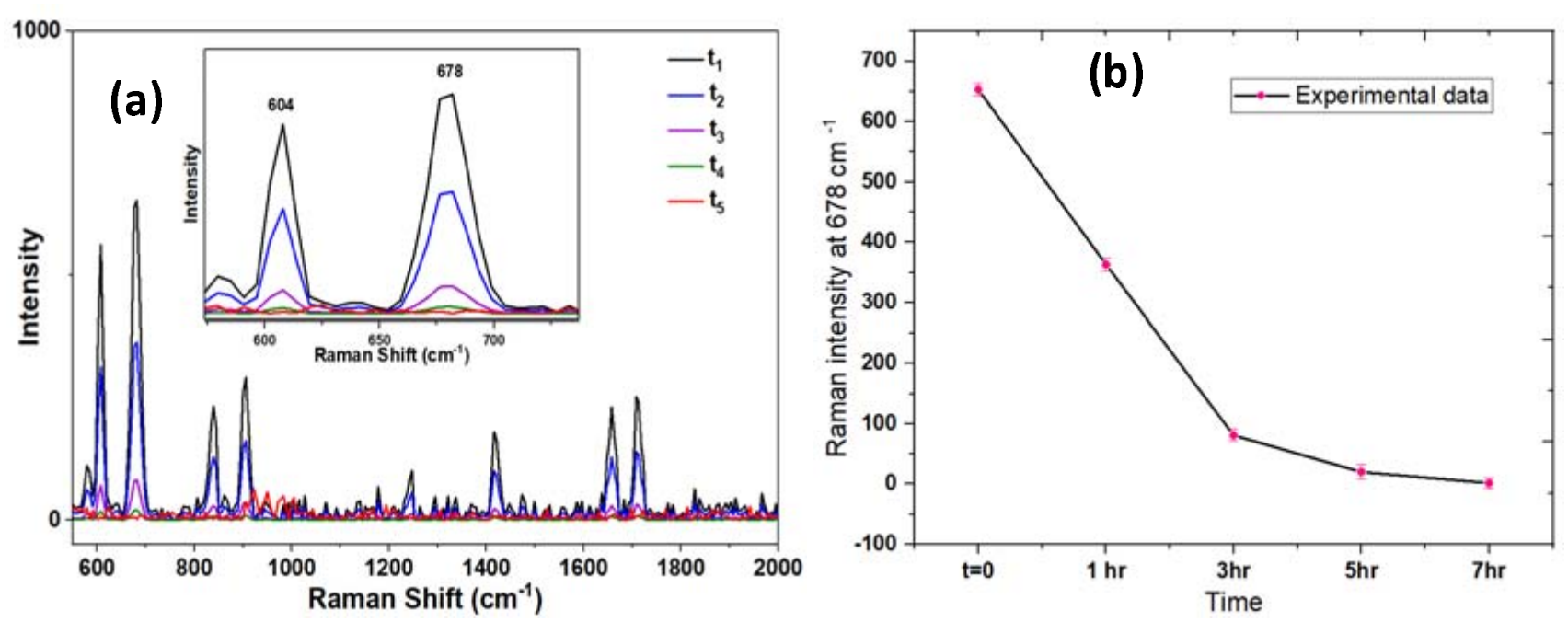
Represents (a) Stability investigation plot; SER spectra for varying time t_1_ = 0 hr, t_2_ = 1 hr, t_3_ = 3 hr, t_4_ = 5 hr, and t_5_ = 7 hr, (b) Raman intensity at 678cm^−1^ versus time plot, showing decay in intensity with time

Average response time to obtain SER spectra is observed 14-17 sec. From literature review and our own recent study, stability and reproducibility is still a challenge.

### 5.2. Stability enhancement strategy for durable composite PVA-AuNPs SERS Substrates

#### 5.2.1 Preparation of PVA-AuNP composite substrate

To address the issues of substrate stability, signal uniformity, and reproducibility, a PVA–AuNP composite nanohybrid substrate was developed. AuNPs were cross linked with PVA hydrogel matrix can be seen from **Fig. 2 (c) and (d)**. As the concentration of PVA affects the properties of the material and nanostructure, optimization of PVA concentration is necessary and plays an important role in performance of stabilized SERS substrate. Therefore, PVA solutions with varying concentrations 1%, 2%, 3%, 4%, and 5% (w/v) were prepared in 5 mL DI water as shown in **Fig. 5**. The mixture was stirred vigorously at 80°C until fully dissolved. 10 μL of AuNPs were then added to each solution and stirred at 60°C to allow proper mixing. Each composite was drop-casted on clean silicon wafers and dried at room temperature and stored in vacuum encapsulation to perform concentration optimization experiment.

**Fig.5.**
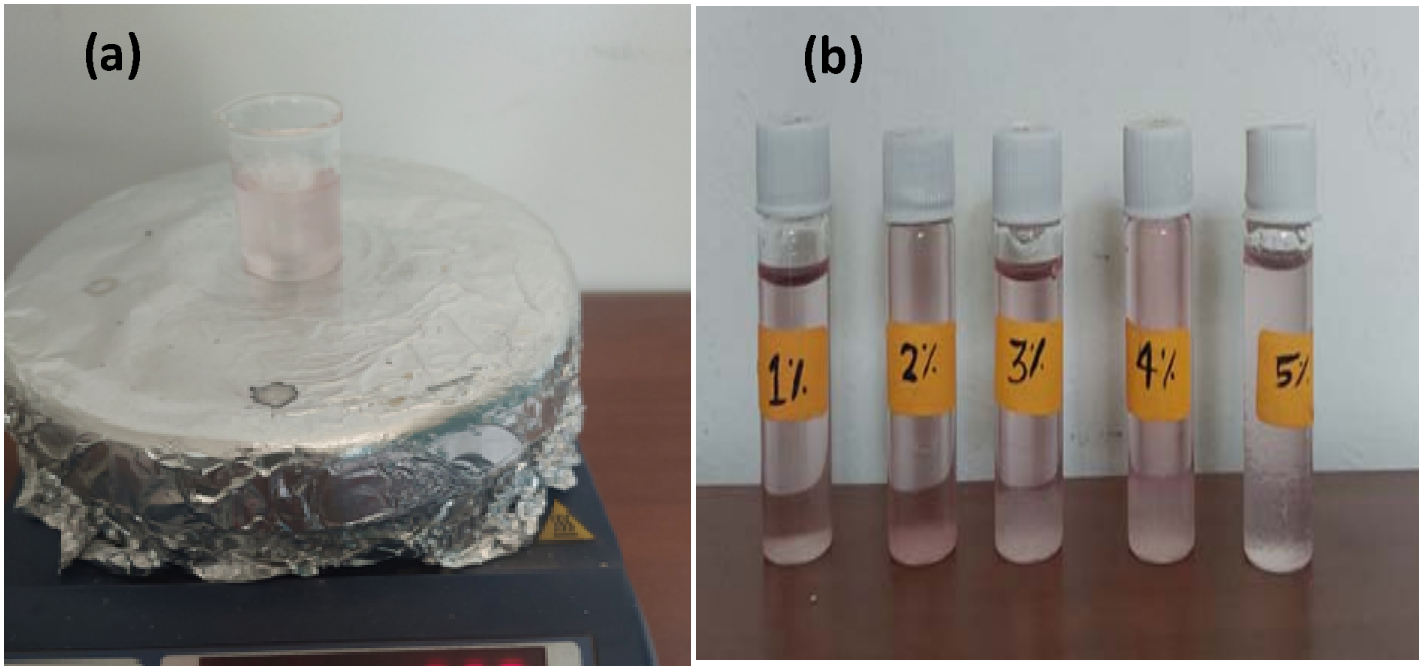
PVA-AuNPs sample preparation for PVA concentration optimization (a) solution while stirring (b) prepared samples with varying concentrations of PVA in AuNPs

#### 5.2.2 Optimization of PVA concentration

To optimize the PVA concentration for further analysis, the prepared PVA-AuNPs composite substrates with varying concentrations (1% to 5%) of PVA were exposed with 10^−7^ M creatinine concentration. The diminished Raman signal intensity for lower (1–3%) PVA concentrations can be observed from **Fig. 6**, which is due to insufficient stabilization at low concentrations. On the other side, for 5% PVA Raman signal intensity also starts decreasing because of excessive matrix thickness at high concentrations, that can reduce analyte–nanoparticle contact. Among all tested PVA concentrations, 4% PVA–AuNP film showed the strongest SERS signal at 678 cm^−1^ for creatinine. This optimized concentration may vary for varying analytes. Additionally, bond formation and breaking can also be analysed from **Fig. 6**. Raman intensity peaks corresponding to all the C-C, C=O, C-H, C-H_2_, C-H_3_, O=C-N, and O-H bond clearly indicates the interaction of creatinine with PVA. Peaks around 3000cm^-1^ are corresponding to PVA that does not interfere with the dominant peaks of creatinine.

**Fig.6.**
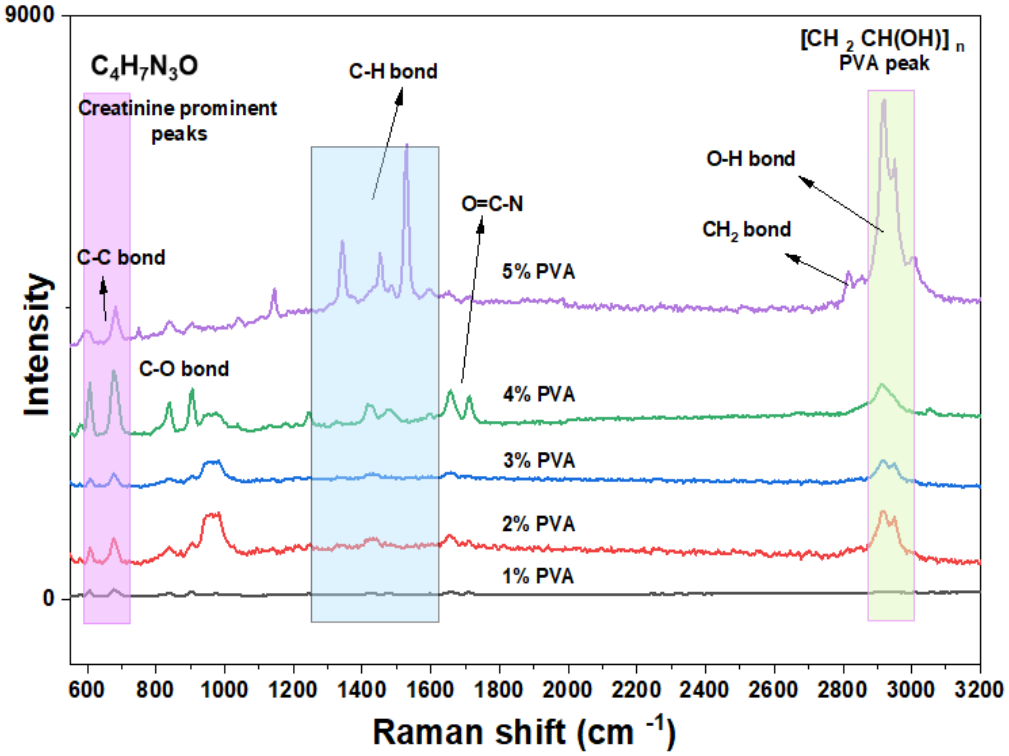
SERS spectra of creatinine for PVA concentration optimization along with the validation of PVA existence

Analysing all the advantages of using PVA hydrogel as a binding and stabilizing agent, and optimizing its concentration for creatinine least detectable concentration (10^-7^ M), 4% of PVA -AuNPs substrate is optimized for further analysis.

#### 5.2.3 SERS analysis using PVA-AuNPs composite substrate

After optimization of PVA concentration, Raman spectra were analysed for all three substrate configurations; (a) creatinine only (b) Creatinine + AuNPs, and (c) Creatinine + AuNPs + PVA. for 10^-7^ M concentration of creatinine. The obtained Raman signal intensity of 1776 with PVA stabilized SERS platform revealed that, this substrate is outperforming the other two substrates. From complete analysis and observing **Fig. 7**, we can depict that for this stabilized platform, the Raman intensity is 10 times higher the intensity obtained with SERS substrate and 10^3^ times higher than that of Raman intensity. Limit of detection is observed to be 10 ^-10^ M. The PVA-AuNPs composite substrate was approximately 200 times more sensitive than the only AuNPs containing SRES substrate towards creatinine sensing near zero concentration.

**Fig.7.**
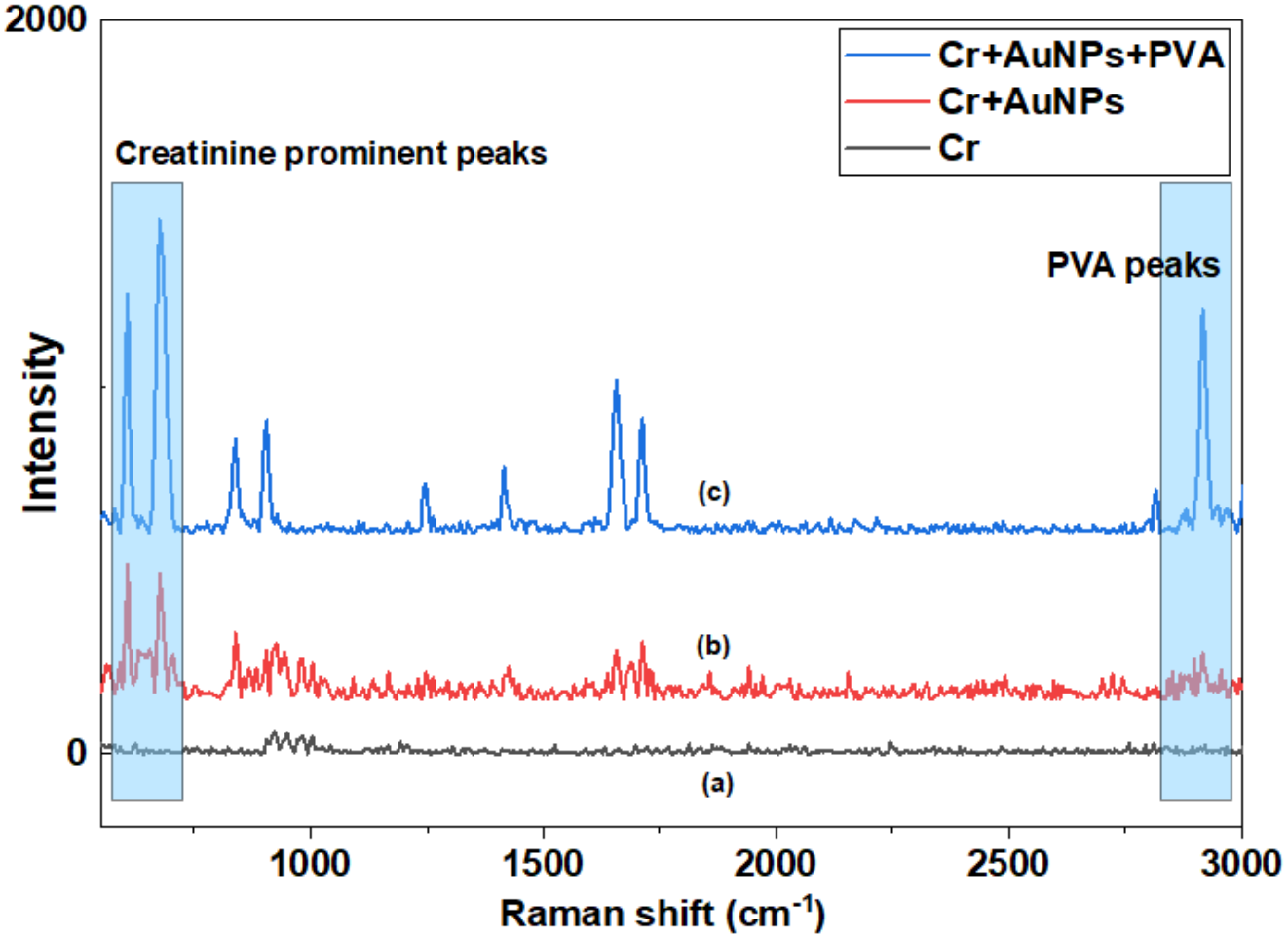
SER spectra for (a) Creatinine (b) Creatinine + AuNPs, and (c) Creatinine + AuNPs + PVA

This enhancement is attributed to an optimal balance between PVA matrix rigidity, AuNP dispersion, and analyte accessibility. These findings confirm that precise control over polymer concentration is crucial to substrate performance.

#### 5.2.4 Stability analysis

Based on an extensive review of existing literature, substrate instability has been identified as one of the most significant challenges in both conventional Raman and Surface-Enhanced Raman Spectroscopy (SERS) systems. Many reported SERS platforms, particularly those based on colloidal metal nanoparticles, suffer from rapid aggregation, environmental sensitivity, and poor repeatability, which often restrict their usability to freshly prepared samples. To overcome these limitations, a PVA-stabilized AuNP SERS substrate was developed with the primary objective of enhancing long-term stability while maintaining high SERS activity. To minimize contamination and reduce the influence of environmental factors such as temperature and moisture, the fabricated substrate was stored in a vacuum-sealed environment at room temperature. After each Raman measurement, the substrate was carefully returned to the closed storage condition to preserve surface integrity. The stability of the optimized PVA–AuNP substrate was systematically monitored over a 40-day period, with Raman spectra recorded at multiple time intervals (1 h, 5 h, 24 h, 2 days, 5 days, 10 days, 15 days, 20 days, 25 days, 30 days, 35 days, and 40 days) under ambient dry conditions. **Fig. 8 (a)**. **Fig. 8 (b)** represents the absolutes numerical values of SERS intensity with time interval.

**Fig.8.**
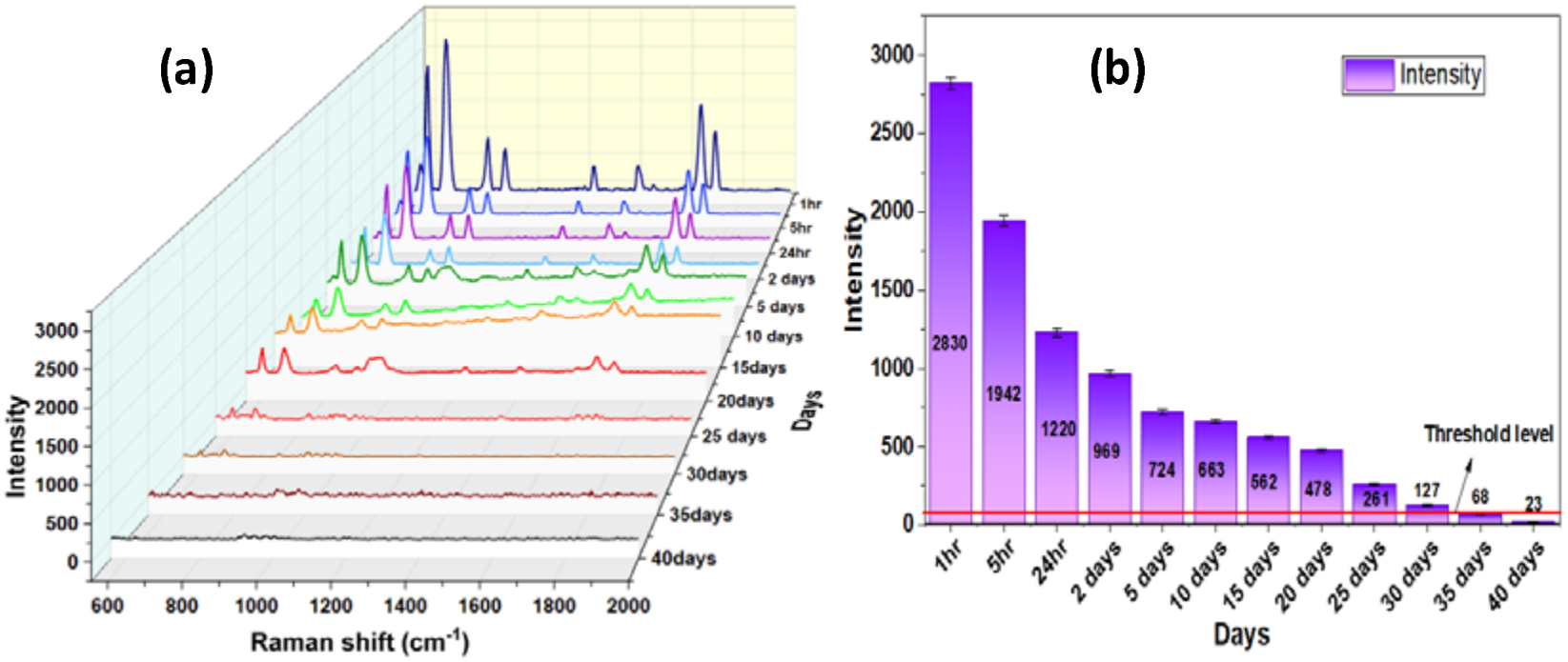
SERS response of creatinine least detectable concentration over time (a) SERS spectra till 40 days (b) bar graph showing average numerical values (5 repetitions) of corresponding intensities decaying with time (red line represents threshold level)

The threshold intensity (represented by the red line) was introduced to define the practical operational lifetime of the substrate. Although the SERS signal gradually decreased with storage time, characteristic creatinine peaks remained distinguishable above a certain minimum intensity. Therefore, an intensity value of approximately 110 a.u., corresponding to nearly 96% reduction from the initial signal, was selected as the threshold below which reliable analytical detection could no longer be ensured. Signal intensities above this threshold were considered to lie within the effective functional zone, whereas those below the threshold were regarded as the instability zone.

To evaluate the temporal repeatability of the developed SERS substrate, the stability experiment was repeated using five substrates fabricated within the same batch, stored under identical environmental conditions, and tested using the same creatinine concentration (10^−7^ M). Raman measurements revealed a gradual decrease in SERS intensity with storage time. The mean SERS intensities were determined to be 2830, 1942, 1220, 969, 724, 663, 562, 478, 261, 115, 68, and 23, corresponding to 1 h, 5 h, 24 h, 2 days, 5 days, 10 days, 15 days, 20 days, 25 days, 30 days, 35 days, and 40 days, respectively with RSD ranging from 0.4 % to 5 % (average RSD 2.4%) calculated. This low RSD is achieved by controlling the aggregation time utilizing PVA as a binding agent.

In this study, the characteristic Raman peaks of creatinine remained clearly detectable till 30 days and after that goes below the threshold level (instability zone) as shown in **fig. 8 (b)**.

This sustained signal response during long time study confirms that the PVA matrix effectively stabilizes the gold nanoparticles and preserves the plasmonic hotspots required for SERS enhancement. The persistence of measurable Raman signals over an extended period demonstrates the functional shelf life (30 days) of the developed substrate and its suitability for repeated and long-term use. The enhanced stability can be attributed to the dual role of PVA, which immobilizes the AuNPs within a physically crosslinked matrix while protecting the active plasmonic surface from environmental variations. This stabilization prevents uncontrolled nanoparticle migration and aggregation, leading to improved signal consistency and repeatability. In addition to long-term stability, the substrate also demonstrates rapid response characteristics, with Raman spectra acquired within 5–8 seconds for each analyte concentration.

The results also indicate that the developed substrate maintained excellent signal consistency during the initial stages of storage, while a modest increase in variability was observed at longer time intervals. This gradual decrease in signal intensity may be attributed to cumulative laser-induced photothermal effects during repeated measurements, together with minor environmental influences and possible structural rearrangements within the physically cross-linked PVA matrix during prolonged storage. Nevertheless, the observed variability remained comparatively low and within an acceptable range for colloidal nanoparticle-based SERS substrates reported in the literature. These findings further support the practical stability and reliability of the developed PVA-stabilized AuNP sensing platform for long-term applications.

It is to be noted that, the temporal stability study is done within one batch of substates only. Batch to batch and spot to spot temporal study is aimed to be done in the future.

Overall, the developed PVA-stabilized SERS substrate combines long shelf life, rapid response, and high sensitivity, thereby addressing key limitations associated with many existing SERS platforms. These findings establish the proposed sensing platform as a reliable and practical platform for the detection of clinically relevant analytes and provide a strong foundation for future validation studies involving real biological samples.

All the observed and calculated data of this study can be seen from **Table 1** and comparative study with existing SERS studies can be seen from **Table 2**.

**Table 1.**
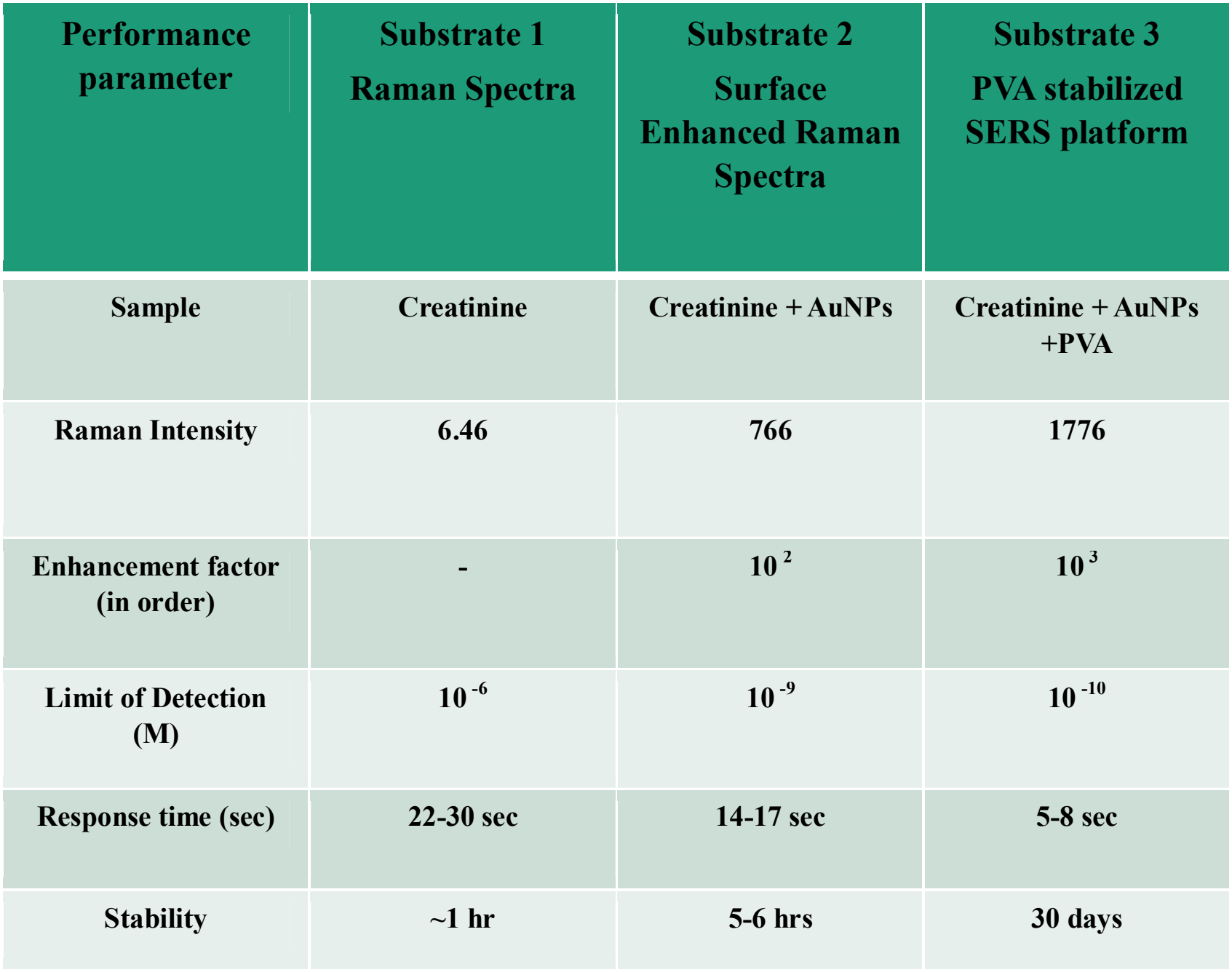
Performance parameters of all three configurations or substrates for creatinine concentration 10^-7^ M (present study)

| **Performance parameter** | **Substrate 1**<br>**Raman Spectra** | **Substrate 2**<br>**Surface Enhanced Raman Spectra** | **Substrate 3**<br>**PVA stabilized SERS platform** |
|---|---|---|---|
| **Sample** | **Creatinine** | **Creatinine + AuNPs** | **Creatinine + AuNPs +PVA** |
| **Raman Intensity** | **6.46** | **766** | **1776** |
| **Enhancement factor (in order)** | **-** | **10<sup>2</sup>** | **10<sup>3</sup>** |
| **Limit of Detection (M)** | **10<sup>-6</sup>** | **10<sup>-9</sup>** | **10<sup>-10</sup>** |
| **Response time (sec)** | **22-30 sec** | **14-17 sec** | **5-8 sec** |
| **Stability** | **~1 hr** | **5-6 hrs** | **30 days** |

**Table 2.** Comparative study of our nanohybrid PVA stabilized platform for creatinine sensing with existing sensor.

| **Material Composition** | **LOD** | **Detection Range** | **Reported Stability / Shelf Life** | **Ref.** |
|---|---|---|---|---|
| AuNPs embedded within MIL-101 (Fe) | 0.1 μM | 1 μM – 100 μM | NR (fresh substrate used) | [15] |
| h-BN/Au NCs (1.68% Au) | – | 10<sup>−2</sup> – 10□□ M | NR (single-use measurements) | [16] |
| MPA-capped SGNS@MPA | 14.6 pM | 0.1 nM – 500 μM | Hours–days (solution instability reported) | [17] |
| Polyelectrolyte multilayers (PAH/PAA) on Au film | 1.47 μM | 1 μM – 10 mM | ~7 days (signal degradation observed) | [36] |
| Nanoporous Cu and Ag nanoflowers | 1.7 pg/mL | – | NR (no shelf-life discussion) | [37] |
| AuNPs + Cucurbituril host–guest system | 12.5 ng/mL | 0.06 – 1.50 μg/mL | Short-term (hours) due to solution aggregation | [38] |
| **core–satellite nanoparticles** | - | 10□□ M | ~10–14 days aggregation prevention | [39] |
| Ag dendritic nanostructures on Au microelectrodes | 0.11 mg/L | 2 – 320 mg/L | ~5–10 days (surface oxidation effects) | [33] |
| **PVA-stabilized AuNP hybrid SERS substrate** | **6.25 nM** | **10 mM – 100 nM** | **≥ 30 days** | **Present study** |

## 6. Conclusion

In this work, a stable and reliable SERS substrate based on PVA-stabilized gold nanoparticles (AuNPs) was successfully developed to solve common problems of poor stability and low repeatability in conventional SERS systems. Gold nanoparticles were synthesized using a simple inverse Turkevich method immerged in PBS/BSA solution, to maintain pH and efficient analyte adsorption. Synthesized AuNPs embedded in an optimized 4% PVA matrix, which effectively prevents nanoparticle aggregation while maintaining strong plasmonic hotspots needed for Raman signal enhancement. As a result, the substrate achieved a decent EF that is hundred times the EF of SERS and thousand time the EF of RS for creatinine (an important biomarker for kidney function). Novelty of this study is the long-term stability of the SERS substrate for 30 days along with the effective working zone and instability zone (separated with a threshold level) quantification and identification, which is rarely reported in existing SERS platforms and have not been achieved till now. The substrate showed excellent temporal stability with low signal variation (RSD - 2.4%) during repeated measurements over 40 days, and a fast response time of 5–8 seconds for spectral acquisition. Overall, this study demonstrates that PVA is an effective stabilizing agent for SERS substrates. The developed platform shows strong potential for practical biomedical sensing and can be extended to detect other clinically important analytes.

## Abbreviation

SERS: Surface-enhanced Raman spectroscopy
TEM: Transmission Electron Microscopy

**There are no sources in the current document.**

PVA: Polyvinyl alcohol
AuNP: Gold nanoparticle
RS: Raman spectroscopy
HPLC: High-performance liquid chromatography
MS: Mass spectrometry
EF: Enhancement factor

## Acknowledgement

Authors, gratefully acknowledges IIT Bombay for financial support in various data collection and characterizations.

## Author contributions

Kavita Sharma conceived the idea; K. Sharma and Nafrin P E performed the experiment and collected data. Kavita Sharma and Hari M Varma analysed the results and wrote the manuscript. Authors have discussed and agreed to the published version of the manuscript.

## Data availability

Data will be made available on reasonable request.

