## Supplementary material for "A hybrid nano-composite PVA-AuNPs stabilized platform for enhanced and durable Raman signal": Supplimentary data

**Appendix A**

**Appendix A.1 - Synthesis of gold nanoparticles**

AuNPs were synthesized using the Inverse Turkevich citrate reduction method that is motivated from original Turkevich citrate reduction method [1]. Before synthesis of AuNPs, all glassware were first cleaned using aqua regia (HNO₃ and HCl mixed in ratio of 1:3) to remove any residual metal contaminants. Inverse Turkevich citrate reduction involves the reduction of gold (III) chloride trihydrate by trisodium citrate under controlled heating and stirring. For the preparation of the trisodium citrate solution, 0.0268 g of trisodium citrate dihydrate was dissolved in 30 mL of DI water to obtain a 3.04 mM solution, which was heated on a magnetic stirrer to 91–95°C. Separately, 0.1 g of gold (III) chloride trihydrate was dissolved in 1 mL of DI water to prepare a concentrated gold stock solution with a final concentration of 254 mM. When the trisodium citrate solution reached 92°C, 990 μL of the gold stock solution was rapidly injected into the heated solution under continuous stirring at 550 rpm for 5–10 minutes. The formation of gold nanoparticles is confirmed by change in colour from pale yellow to deep red as shown in **Fig. 1**. To assess the stability of the synthesized AuNPs and maintain the pH level, under physiological conditions, 0.1 mM phosphate-buffered saline (PBS)/BSA was added to a portion of the nanoparticle solution, while another sample without buffer served as a control**.**

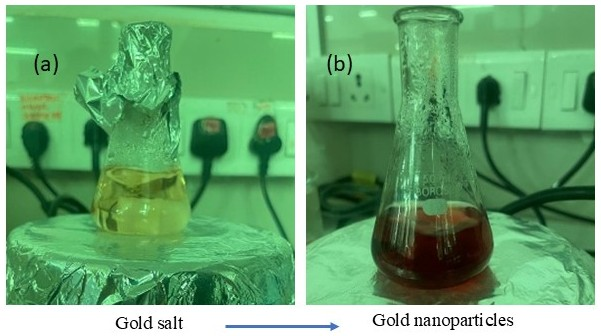

**Fig. 1** – Represents colour change in reaction mixture solution (a) before; gold salt

(Au ^3+^), and (b) after; gold nanoparticles (Au ^0^)

**Appendix A.2 - Raman spectra of powdered and aqueous creatinine**

Initially, Raman spectra of powdered and aqueous creatinine were recorded to identify the characteristic peak. For powdered creatinine, the sample was directly placed on a silicon wafer. For the aqueous form, 2 μL of prepared 10⁻² M was drop-casted onto the wafer and dried. This served as the reference peak for all further analyses. Raman spectra were recorded using a confocal Raman microscope as introduced in **section 2** equipped with a 532 nm laser, laser power of 2.5 mW, and exposure time of 1 sec. The spectral range was adjusted to capture relevant vibrational modes of creatinine. Raman spectroscopy of creatinine was first performed in both powdered and aqueous forms to identify its distinct vibrational signatures. Pure creatinine in powder form exhibited several Raman-active vibrational modes. However, in aqueous solution, most of these peaks diminished due to changes in molecular conformation with distinct Raman peak at 678 cm⁻¹, which corresponds to the C–NH₂ bending and C=O stretching vibrations attributed to ring dehydrogenation and shear modes and aligns closely with the 671 cm⁻¹ peak observed in the solid phase. This 678 cm⁻¹ peak was chosen as the marker band for all subsequent analyses as shown in **Fig. 5(a).** This shift in Raman peak is also reported in literature [2].

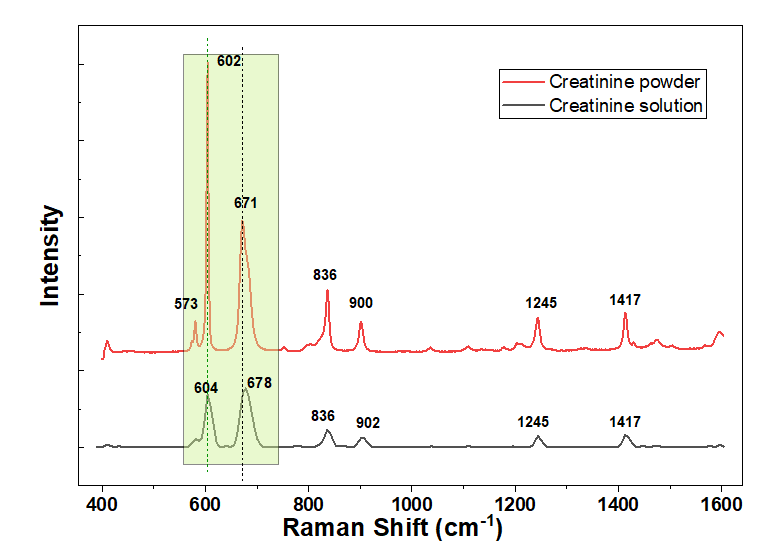

**Fig. 1. –** Raman Spectra corresponding to creatinine powder and its aqueous solution showing shift in dominant peak positions
